# ANDROMEDA: A Non-Redundant Gene Catalog Integrates Functional and Taxonomic Investigation of the Human Oral Microbiome

**DOI:** 10.64898/2026.12.17.774874

**Authors:** Issac Chaudry, Michael France, Jacques Ravel

## Abstract

Despite growing evidence supporting a role for the oral microbiome in human health, limited mechanistic and functional insight hinders the development of tractable clinical interventions that leverage the microbiome. State-of-the-art ‘omics approaches that can provide such insight include shotgun metagenomics and metatranscriptomics, which assess microbial community composition and transcriptional activity, respectively. However, analyzing and interpreting these complex datasets remains challenging. To facilitate these efforts, we developed ANDROMEDA, a non-redundant gene catalog for the oral microbiome and a complementary analytical framework. Over a 100,000 microbial genomes and metagenome-assembled genomes were processed to generate the ∼ 7 million non-redundant genes in ANDROMEDA. The genes are annotated with taxonomic and functional information, enabling the characterization of microbial composition, functional potential, and gene expression. This approach allows ANDROMEDA to attribute specific functions to individual taxa, thereby providing a detailed investigation of the oral microbiome. As we demonstrate, ANDROMEDA provides a foundational resource and analytical framework to advance mechanistic understanding of the oral microbiome, which will accelerate translational applications.

## Introduction

From early descriptions of the human microbiome via microscopy and culturomics to the advent of molecular techniques and the Human Microbiome Project^1^, a growing body of data supports a role for the human microbiome in health and disease^2^. Culture-independent approaches, especially metataxonomic 16S ribosomal RNA (16S rRNA) gene sequencing, have been extensively used to characterize the taxonomic composition of the human microbiome across body sites, including the gut, oral, vaginal, and skin microbiomes^1, 2^. These data suggest that microbial communities at these sites can be associated with adverse clinical states. For example, the composition of the gut, oral, vaginal, and skin microbiomes is associated with inflammatory bowel disease, dental caries, sexually transmitted infections, and atopic dermatitis, respectively^2–5^. While metataxonomic approaches have been useful for identifying associations between microbial composition and human disease, they provide coarse taxonomic resolution, do not profile functional capacity or activity of the community, and lack the ability characterize non-bacterial components (*e.g.*, fungi, viruses) of the microbiome. There is a growing appreciation that limiting analysis of the human microbiome to species-level composition overlooks the intricate functional interactions within the microbial community^6^ and between the host and the microbes^7, 8^. Elucidating these functional interactions is critical to translating human microbiome science towards clinical impact.

Functional characterization of the human microbiome is often achieved through shotgun metagenomic data to assess gene- and strain-level genomic content, and metatranscriptomic data to assess *in situ* transcriptional activity^9, 10^. Although metagenomics and metatranscriptomics can capture higher-resolution functional information and have offered novel insights, the inherent complexity of microbiome biology and the scale of these datasets hinder the generation of mechanistic and clinically actionable insights^11^. Reference gene catalogs tailored to specific ecosystems offer a reliable and tractable approach for analyzing and interpreting metagenomic and metatranscriptomic data^12, 13^.

The oral microbiota inhabit the oral cavity and upper pharynx – including the tongue, mucosal epithelia, dental surfaces, gingiva, palate, and saliva – and consist of a diverse community of bacteria, archaea, fungi, protozoa, and viruses^5, 14^. A ‘healthy’ eubiotic oral microbiome exhibits remarkable spatial organization across distinct sub-anatomic compartments. This organization reflects the ecological niches sustained by the heterogeneity in host anatomy and physiology across different regions of the oral cavity. For example, the rigid surface of tooth enamel is a different ecosystem than the papillate dorsum of the tongue, which in turn differs from the mucosal buccal epithelia^15^. Unsurprisingly, sequencing-based approaches and advanced *in situ* microscopy^16^ have shown that different microbes are enriched at each site^5, 15, 17^. Compositional profiling of the oral microbiome via metataxonomics and metagenomics suggests there is no monolithic or universally dysbiotic oral microbiome; instead, disease-associated perturbations in microbial composition are specific to both the disease and the oral site^18^. Dental caries, for example, are associated with biofilm formation on tooth enamel (*i.e.*, dental plaque) by acid-tolerant and acid-producing microbes; the specific etiologic agents remain unclear, though *Streptococcus mutans*, *Lactobacillus*, and *Veillonella* species have been implicated^5, 19^. Periodontal disease is associated with enrichment of *Porphyromonas*, *Treponema*, *Tannerella*, *Filifactor*, *Peptoanaerobacter*, and *Saccharibacteria* species in the periodontal pocket^20^. Oral cancers have also been associated with the oral microbiome (*i.e.*, salivary microbiome), including *Candida*, *Prevotella*, *Veillonella*, *Fusobacterium*, and *Parvimonas* species^5, 21^. A significant proportion of oral cancers are caused by persistent human papillomavirus (HPV) infection; however, the contribution of the oral microbiome to HPV infection susceptibility, clearance, and persistence remains unclear^22–24^.

While metatranscriptomic and metagenomic studies of the oral microbiome have provided initial functional insights, current analytical approaches rely on genome-level references or general, uncurated reference databases that are not optimized for the oral microbiome, limiting the depth and specificity of functional interpretation. A curated reference gene catalog with an interpretable analytical framework remains a critical unmet need for robust functional interpretation of oral microbiome metagenomic and metatranscriptomic data. Here, we present ANDROMEDA, a non-redundant gene catalog for the oral microbiome with taxonomic and functional annotation designed to enable the interrogation of function-centric questions from metagenomic and metatranscriptomic data, including (1) which microbes and functions are present, and at what relative abundance (2) what genes the microbes are expressing, and (3) how specific microbes are regulating their gene expression. ANDROMEDA is built by processing over 100,000 genomes and metagenome-assembled genomes to yield ∼7 million non-redundant genes that represent the meta-pangenome of the human oral microbiome. Here, we describe its construction, validation, and application using publicly available oral metagenome and metatranscriptome data to demonstrate its ability to provide functional insights into the oral microbiome.

## Results

### Construction of the Non-Redundant Gene Catalog

ANDROMEDA was constructed by processing publicly available metagenomes, isolate genomes, and metagenome-assembled genomes (MAGs) (**Figure 1A**). All accession numbers for publicly available data can be found in **Table S1**. We included bacterial reference genomes from the eHOMD database^25^ and relevant fungal and viral reference genomes. We also incorporated over 100,000 publicly available MAGs from The Human Reference Oral Microbiome (HROM) catalog^26^, which were generated from 7,956 metagenome samples from 21 countries collected from different oral sites. We processed the publicly available metagenomes (n=1,003) from the Human Microbiome Project (HMP) using a *de novo* assembly and binning pipeline (**Figure 1B**) to subsequently generate an additional 20,887 high-quality MAGs (>70% complete and <10% contamination) (**Figure 1C-D**).

**Figure 1:**
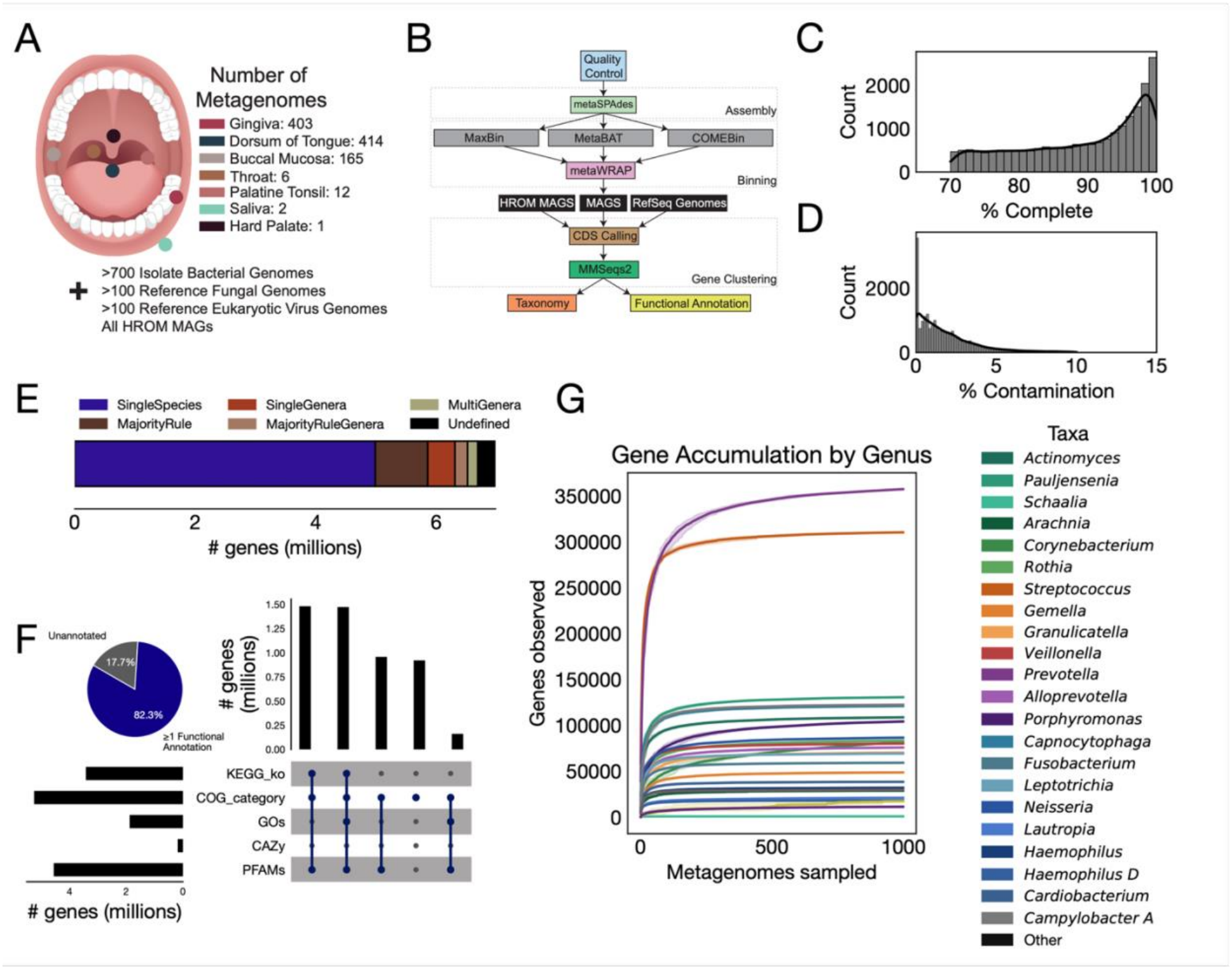
Constructing ANDROMEDA. (**A**) An overview of the reference genomes, metagenome-assembled genomes (MAGs), and metagenomes that were processed to generate ANDROMEDA. (**B**) The bioinformatic pipeline we used to generate MAGs from metagenomes and construct ANDROMEDA. (**C-D**) The CheckM quality metrics of the MAGs that were included in ANDROMEDA (>70% complete and <10% contaminated). (**E**) A summary of how the non-redundant gene clusters were assigned taxonomy. (**F**) The proportion of genes annotated with different functional schemes. (**G**) Gene accumulation curves generated per genus using the 1,003 metagenomes we processed to include in ANDROMEDA.

Genes inferred from MAGs and isolate genomes were rigorously clustered and processed (see methods) to yield a non-redundant gene catalog containing 6,980,760 genes, of which 5,856,476 genes (83.9%) have species-level taxonomic assignment and 660,793 genes (9.5%) were resolved to genus-level taxonomic assignment. Taxonomy could not be resolved for 295,073 genes (4.2%) that originated from unbinned contigs with ambiguous taxonomic assignment (**Figure 1E**). Over 80% of the genes in ANDROMEDA were annotated with at least one functional annotation by eggNOG^27^ mapper (**Figure 1F**). Approximately 5 million genes were annotated with either Cluster of Orthologous Genes (COG) or a protein family (PFAM), and approximately 3.5 million genes were annotated with a KEGG ortholog function.

After constructing ANDROMEDA, we assessed how completely the non-redundant gene catalog captures the pangenomes of bacterial genera prevalent in the oral microbiome (**Figure 1G**). Using 1,003 oral metagenomes from the HMP, we generated gene accumulation curves for each genus, counting the number of unique genes detected as metagenomes were added incrementally at random. All accumulation curves plateaued rapidly, indicating that ANDROMEDA captures the gene content for each genus tested. Of the genera we tested, ANDROMEDA captured the most genes for *Prevotella* and *Streptococcus*, two diverse and prominent genera in the oral microbiome.

### ANDROMEDA Accurately Infers Oral Microbiome Composition

After constructing ANDROMEDA, we tested its ability to infer the taxonomic composition of oral microbiome metagenomic samples. We simulated synthetic metagenomic data of mock oral microbiome communities with known species-level compositions between 1 x 10^-5^ and 1 x 10^-1^ relative abundance (**Figure S1**). We mapped the simulated reads for each synthetic community to ANDROMEDA and used the mapping results to infer the gene-length-corrected taxonomic relative abundance. Because the oral microbiome harbors high species diversity, the species-level composition inferred by ANDROMEDA was summarized at the genus level to facilitate interpretation and visualization. We found the genus-level taxonomic composition inferred by ANDROMEDA was concordant with the expected composition of the synthetic communities (r = 0.982) (**Figure 2A-B**). The species-level concordance between the expected composition and the ANDROMEDA-inferred composition was r = 0.825 (**Figure S2**). Of the taxa included in the synthetic communities, ANDROMEDA was less accurate in inferring the relative abundance of human adenovirus (HAdV) and *Candida* species, likely a result of its gene-based design which does not account for the larger proportion of intergenic, non-coding regions in fungal and other eukaryotic genomes.

**Figure 2:**
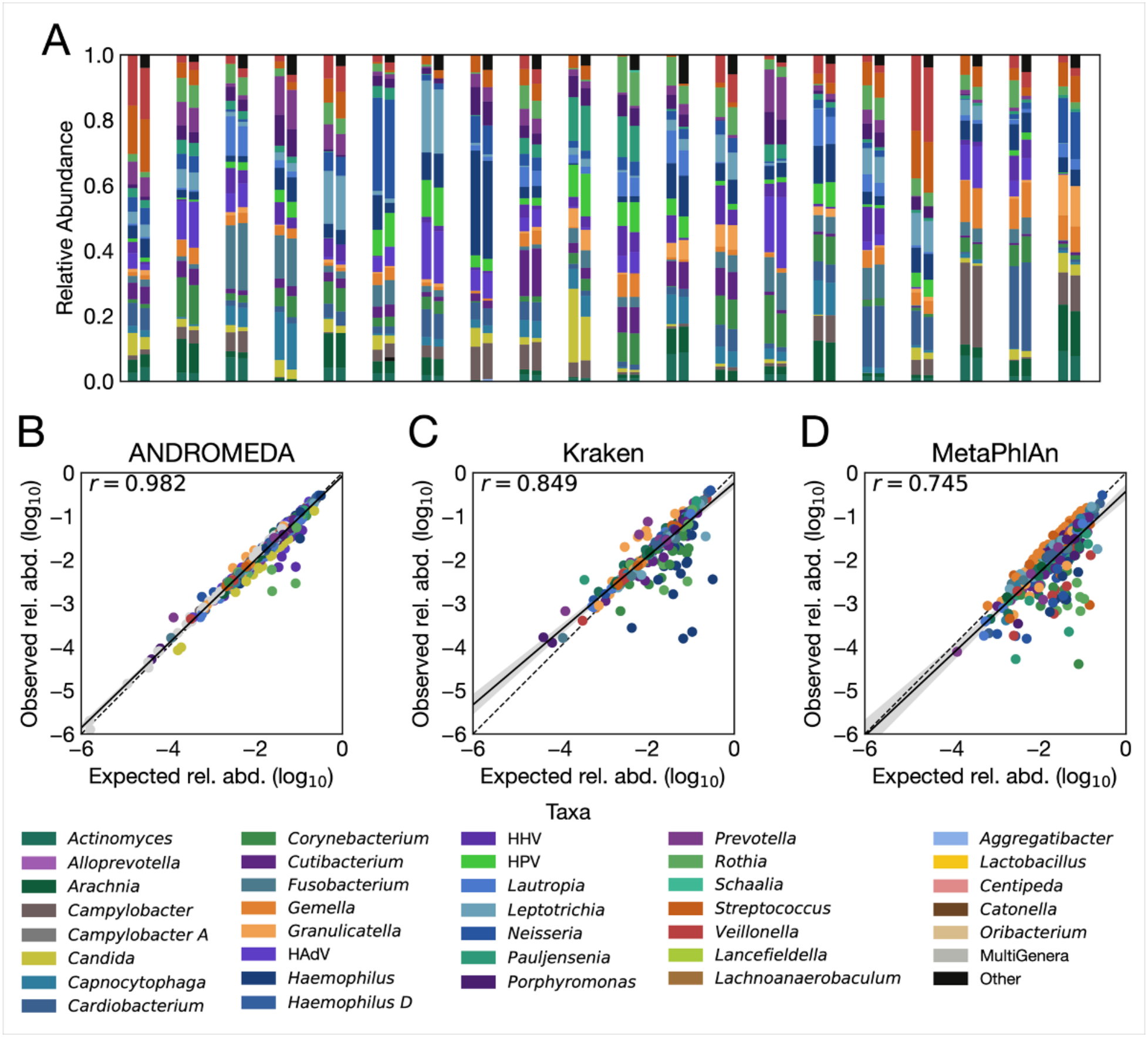
Validating ANDROMEDA with Simulated Oral Microbiome Communities. (**A**) Pairs of stacked bar plots representing the expected (left) and observed (right) compositions of twenty simulated mock communities. (**B**) Correlation between expected and observed relative abundances, as inferred by ANDROMEDA (Pearson r = 0.982). (**C-D**) Correlation between expected and observed relative abundances, as inferred by Kraken and MetaPhlAn with the respective HROM reference (Pearson r = 0.849 and 0.745, respectively). HAdV: Human adenovirus, HHV: Human herpesviruses, HPV: Human papillomavirus

The taxonomic compositions of the simulated synthetic oral microbiome communities were also inferred by Kraken2^28^ and MetaPhlAn4^29^, two published tools for metagenome taxonomic characterization. This analysis allowed us to compare the performance of ANDROMEDA with current standard approaches for taxonomic characterization of oral microbiome metagenomes. Our results showed that Kraken2 and MetaPhlAn4 both inferred the expected taxonomic composition with a Pearson’s correlation lower than ANDROMEDA (r _Kraken_ = 0.849 and r _MetaPhlAn_ = 0.745) (**Figure 2C-D**). Kraken2 was the least accurate in estimating the relative abundance of *Actinomyces*, *Neisseria*, and *Rothia* species, while MetaPhlAn4 underestimated the relative abundance of *Gamella*, *Pauljensenia*, *Rothia*, and *Streptococcus* species.

### Taxonomic Composition of the Oral Microbiome

Next, we mapped the 1,003 oral metagenomes from the Human Microbiome Project (HMP) to ANDROMEDA to profile the taxonomic composition of the oral microbiome. Of the 1,003 samples, 982 were collected from either the buccal mucosa (n=165), dorsum of the tongue (n=414), or the gingiva (n=403). Hierarchical clustering of the resulting taxonomic profiles revealed clustering by oral site of origin (**Figure 3A**). This result was further supported by a two-dimensional embedding of the taxonomic profiles that again produced clustering by oral site (**Figure 3B**). The embedding also revealed two subclusters of samples from the dorsum of the tongue: a larger cluster characterized by higher relative abundance of *Prevotella* and *Alloprevotella* species and a smaller cluster of samples with higher relative abundance of *Neisseria* and *Haemophilus* species. Additionally, concordant with previous oral microbiome research, we find that different oral sites are enriched for specific taxa (**Figure 3C**). Specifically, buccal mucosa samples had a higher relative abundance of *Streptococcus* species, whereas gingival samples were enriched for *Actinomyces* species, and the dorsum of the tongue had a higher relative abundance of *Prevotella* species.

**Figure 3:**
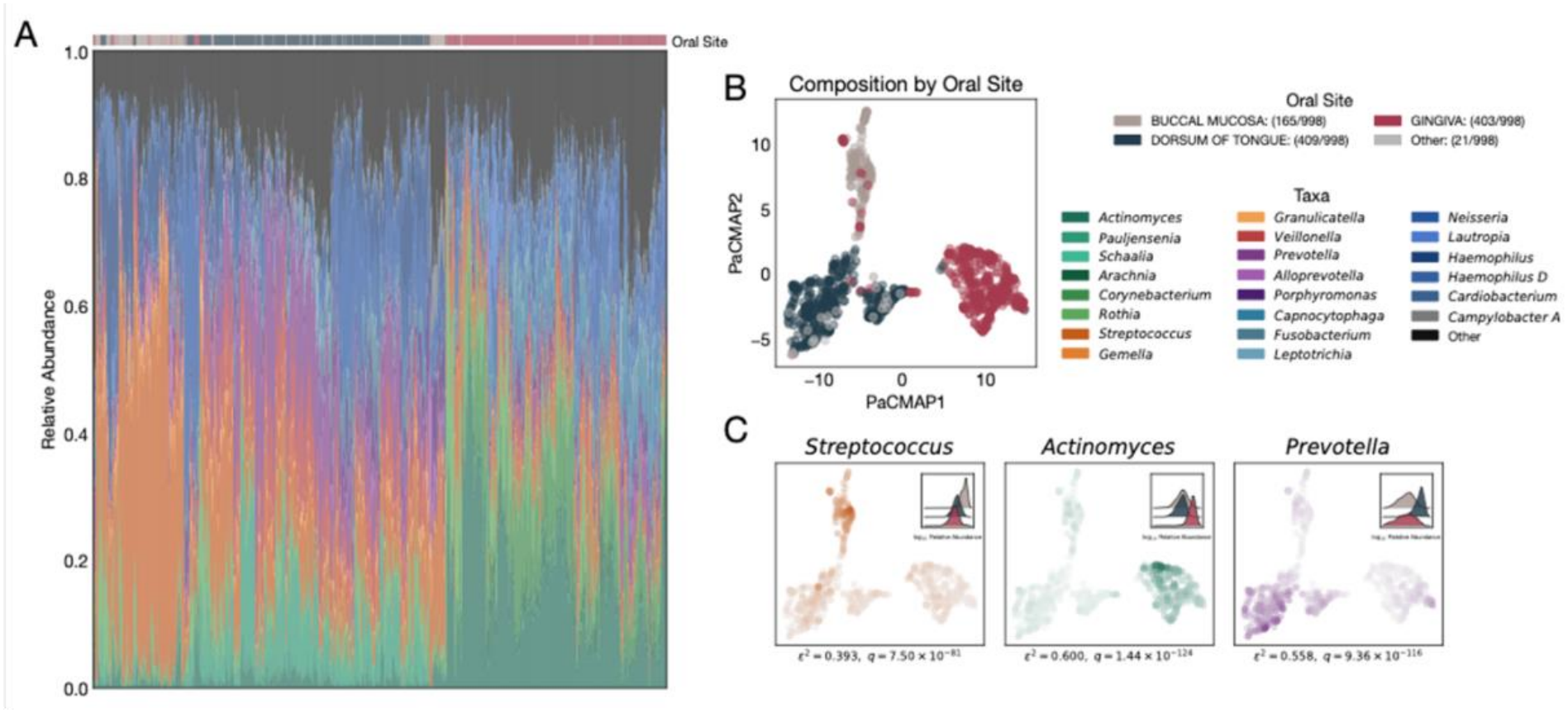
Taxonomic Composition of the Oral Microbiome. (**A**) Stacked bar plots summarizing the taxonomic composition of the 1,003 metagenomes we processed for ANDROMEDA. The samples were clustered using their taxonomic composition. The color bar above the stacked bar plots indicates the oral site the sample was collected from. (**B**) A PaCMAP dimensionality reduction of the taxonomic composition of 1,003 metagenomes with samples colored by the oral collection site. (**C**) Different genera are enriched at each oral site. The PaCMAP embedding of all samples is colored by the relative abundance of different genera, with darker hues indicating higher relative abundance. The inset plots the relative abundance distribution of each genus in the three oral sites.

### Microbial Functional Composition Across Oral Sites

The harmonized taxonomic and functional annotations in ANDROMEDA enabled us to describe functions that are differentially prevalent between oral sites and infer which taxa harbor those functions at each site. Using the 1,003 HMP oral metagenomes mapped to ANDROMEDA, we assessed the KEGG and CAZy functional content of the oral microbiome across three well-represented oral sites: the gingiva, dorsum of the tongue, and buccal mucosa.

An embedding derived from a presence-absence matrix of KEGG features in the metagenomes showed that each oral site harbors a unique KEGG functional repertoire with some shared functions between them (**Figure 4A**). We found 2,057 KEGG functions that were differentially prevalent between the three oral sites, defined as KEGG functions with a *Δ Prevalence ≥ 0.3* and *q ≤ 0.05* (**Figure 4B**). The differentially prevalent KEGG functions included metabolite processing and environmental stress response pathways in microbial communities on the dorsum of the tongue and the gingiva (**Figure 4C-D**).

**Figure 4:**
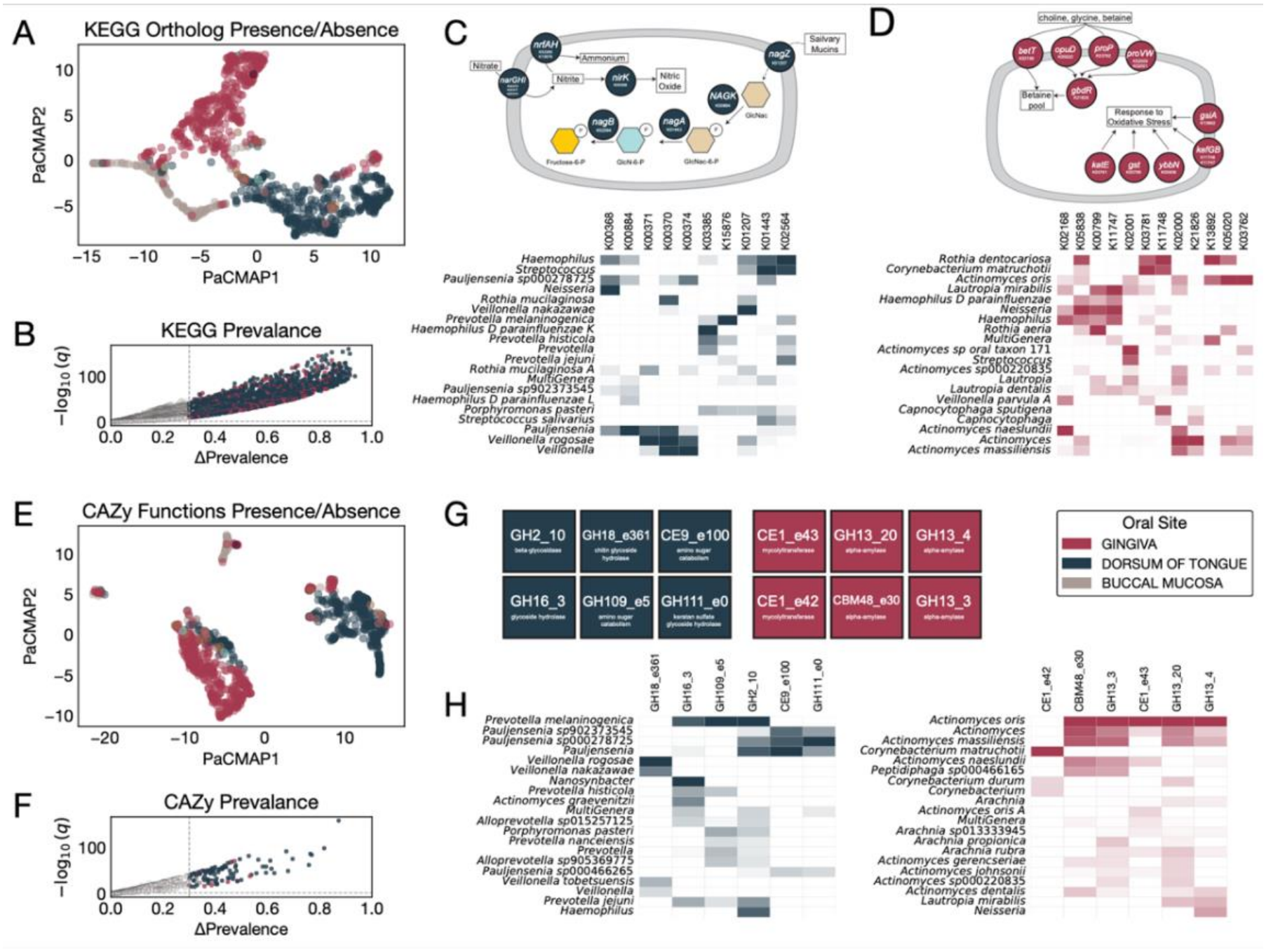
Functional Composition of the Oral Microbiome. (**A**) A PaCMAP embedding of 1,003 oral metagenomes based on the presence-absence of KEGG functions. Samples are colored by oral site. (**B**) A scatter plot of differentially prevalent KEGG functions, with the x-axis showing the difference between the site with the highest and lowest prevalences and the y-axis showing the *q*-value. The significant functions (*Δ Prevalence ≥ 0.3* and *q ≤ 0.05*) are colored by the oral site with the highest prevalence. (**C-D**) Pathways that are represented by the differentially prevalent KEGG functions on the dorsum of the tongue and the gingiva, respectively. The heatmaps show which taxa encode each function in the pathways. (**E**) A PaCMAP embedding of the 1,003 metagenomes based on the presence-absence of CAZy functions. The color indicates the oral site. (**F**) Differentially prevalent CAZy functions are plotted with the x-axis showing the difference between the site with the highest and lowest prevalence and the y-axis showing the *q*-value. The significant CAZy functions are colored by the oral site with the highest prevalence. (**G**) The specific CAZy functions differentially prevalent on the dorsum of the tongue and in the gingiva. (**H**) Heatmaps showing the relative contribution of the different taxa to the abundance of each of the differentially prevalent CAZy functions at each oral site.

On the dorsum of the tongue, we found a higher prevalence of KEGG functions belonging to the *nar*, *nir*, *nrf*, and *nag* gene clusters. The *nar*, *nrf*, and *nir* gene clusters contribute to the catabolism of dietary nitrates to ammonium, nitrite, and nitric oxide (**Figure 4C**). The *nag* gene cluster contributes to the uptake and utilization of salivary mucins. In addition to identifying differentially prevalent KEGG functions, we demonstrate how the per-gene taxonomic and functional annotations in ANDROMEDA provide insight into which specific taxa contribute to the relative abundance of each of the KEGG functions. On the dorsum of the tongue, the *nar*, *nrf*, and *nir* gene clusters were contributed by *Haemophilus*, *Prevotella*, *Pauljensenia*, and *Veillonella* species, and the *nag* cluster was contributed mostly by *Streptococcus*, *Haemophilus* and *Porphyromonas* species, respectively.

The differentially prevalent KEGG functions in the gingival microbiome were related to cellular responses to osmotic and oxidative stress. The *pro*, *opu*, and *bet* gene clusters enable transport of osmoprotectants, including choline, glycine, and betaine, from the extracellular environment (**Figure 4D**). Applying the taxonomic assignments from ANDROMEDA, we found that these gene families were largely attributable to *Actinomyces* and *Lautropia* species, with minor contributions from *Rothia*, *Haemophilus*, and *Neisseria* species. The *kat*, *gst*, *ybb*, *kef*, and *gsi* gene clusters contribute to cellular pathways that respond to oxidative stress, and they were contributed largely by *Rothia*, *Haemophilus*, and *Neisseria* species with minor contributions from *Streptococcus*, *Actinomyces*, and *Lautropia* species.

Because ANDROMEDA offers multiple functional annotation schemes, we also summarized the mapping results by CAZy annotation and repeated the analysis performed for KEGG functions. Dimension reduction of the CAZy presence-absence matrix discriminated between oral sites, though less distinctly than the KEGG-based ordination (**Figure 4E**), and 109 CAZy functions were differentially prevalent between oral sites (**Figure 4F**). The differentially prevalent CAZy functions were related to the degradation of diet-derived carbohydrates, maintenance of cell membranes and cell walls, and uptake of host glycans (**Figure 4G**). The dorsum of the tongue and the gingiva were enriched in glycoside hydrolases with different substrate specificity, reflecting the different carbohydrate availability at each site. The breakdown of host keratan sulfates was specific to the tongue dorsum, whereas the anabolic functions for cell wall mycoloylation were specific to the gingiva. *Prevotella*, *Veillonella*, and *Pauljensenia* species contributed the differentially prevalent CAZy functions on the tongue dorsum, while *Corynebacterium*, *Actinomyces*, and *Lautropia* species contributed them in the gingiva (**Figure 4H**).

### Integrating Metagenomic and Metatranscriptomic Sequence Data using ANDROMEDA

Next, we demonstrate how the gene-centric construction of ANDROMEDA enables paired analysis of metagenomic and metatranscriptomic sequence data to assess which microbes are present and which functions are expressed. We re-analyzed a previously published dataset from Belstrøm et al.^30^, a cross-sectional study comprising paired metagenomic and metatranscriptomic data from saliva of healthy controls, participants with dental caries, and participants with periodontitis (n = 10 per group). We mapped the metagenomic sequence data to ANDROMEDA to infer genus-level relative abundance and mapped the metatranscriptomic sequence data to summarize genus-level relative contribution to the community transcriptome (**Figure 5A**). Metagenomic and metatranscriptomic taxonomic profiles were largely concordant, but several taxa over- or under-contributed to the transcriptome relative to their genomic abundance. *Streptococcus* species were consistently enriched in the metatranscriptome across all samples (*i.e.*, contributed to the metatranscriptome at a higher level than their relative abundance in the metagenome predicted), while *Rothia*, *Schaalia*, and *Actinomyces* were enriched in the metagenome (*i.e.*, contributed to the metatranscriptome at a lower level than their relative abundance in the metagenome predicted) (**Figure 5A**).

**Figure 5:**
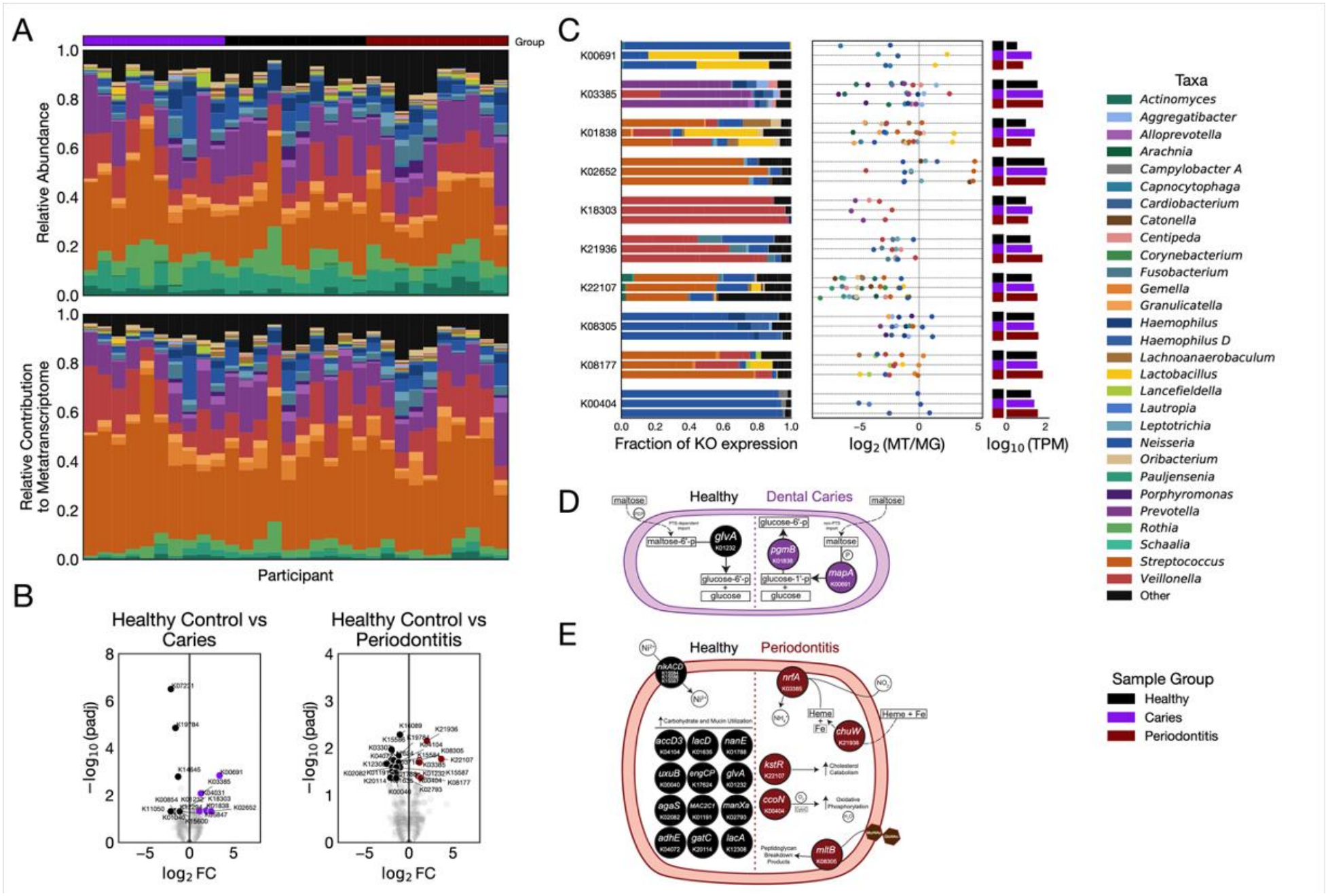
Integrating Metagenomics and Metatranscriptomics with ANDROMEDA. A re-analysis of data from Belstrøm et al.^30^ (**A**) The top panel plots the relative abundance of each genus in the metagenome, and the bottom panel plots the relative contribution of each genus to the metatranscriptome. The participants are ordered on the x-axis. The color bar above the stacked bar plots indicates if the participant is a healthy control, had dental caries, or had periodontitis. (**B**) Volcano plots displaying the KEGG differential expression results between samples from healthy controls and patients with dental caries (left) and between healthy controls and patients with periodontitis (right). KEGG functions that were significant are colored and annotated with the KEGG ortholog number. (**C**) The far-left panel shows the relative contribution of different taxa to the expression of each KEGG function that was expressed higher in dental caries or periodontitis. The middle panel plots the ratio of the metatranscriptomic expression to the metagenomic relative abundance for each significant KEGG function by different taxa. The far-right panel displays the raw TPM count as a bar plot for each of the significant KEGG functions between the three groups. (**D-E**) Inferred pathways that were represented by the differentially expressed KEGG functions in (**D**) dental caries and (**E**) periodontitis.

We next performed community-wide differential gene expression analysis to identify differentially expressed genes between each disease group (*i.e.,* dental caries and periodontitis) and healthy controls by collapsing the per-gene read counts in the metatranscriptome and metagenome by their respective KEGG annotation (**Figure 5B**). The metatranscriptome read counts were normalized by the metagenome read counts (see methods), so the differential expression results reflect differential gene regulation. We found 17 KEGG functions that were differentially expressed (*|log_2_FC| ≥ 1* and *p_adj_ ≤ 0.05*) between healthy controls and dental caries, of which 5 had increased expression in the dental caries group. We identified 26 differentially expressed functions between healthy controls and periodontitis, and six showed increased expression in periodontitis.

Using the taxonomic annotations provided by ANDROMEDA, we interrogated which taxa contributed to the expression of the differentially expressed functions. The functions with increased expression in the dental caries or periodontitis group were generally expressed by the same taxa in all three groups, but some functions were expressed by different taxa in the disease states (**Figure 5C**). For example, K00691 (*mapA*, maltose phosphorylase) and K01838 (*pgmB*, beta-phosphoglucomutase) were both overexpressed in dental caries compared with healthy controls and were expressed only by *Lactobacillus* species in the dental caries group. In healthy controls, expression of these genes was isolated to *Neisseria* and *Streptococcus* species, respectively. To show how mapping to ANDROMEDA accommodates integrating metagenomic and metatranscriptomic data, we normalized the metatranscriptomic expression of each function, per taxon, to its abundance in the metagenome. The resulting ratio, *MT/MG*, distinguishes whether a function’s expression by a given taxon reflects the taxon’s genomic abundance (composition) or per-genome transcriptional activity (regulation). Of the 11 functions with higher expression in dental caries or periodontitis, only seven were observed to have an *MT/MG* ratio greater than one in at least one taxon: K00691 (*mapA*, maltose phosphorylase), K03385 (*nrfA*, nitrite reductase), K01838 (*pgmB*, beta-phosphoglucomutase), K02652 (*pilB*, type IV pilus assembly protein), K08305 (*mltB*, peptidoglycan lytic transglycosylase B), K08177 (*oxlT*, oxalate:formate antiporter), and K00404 (*ccoN*, cytochrome-c oxidase) (**Figure 5C**).

The taxonomic and functional annotations also allowed us to infer the pathophysiological context for the differentially expressed functions in the dental caries and periodontitis groups. In dental caries (**Figure 5D**), the differentially expressed genes indicated different carbohydrate, uptake and utilization pathways between healthy controls and dental caries, especially by *Lactobacillus* species. The highly expressed functions in the periodontitis group included the expression *chuW* (K21936) by *Veillonella* species which is responsible for heme degradation and iron acquisition. Heme and iron are important co-factors for nitrite reduction by *nrfA* (K03385)^31^, another gene with increased expression by *Veillonella* species in periodontitis (**Figure 5E**). Additional pathways we found upregulated in periodontitis include cholesterol catabolism, oxidative phosphorylation, and peptidoglycan recycling by *Neisseria*, *Haemophilus*, and *Streptococcus* species. The healthy controls overexpressed functions involved in carbohydrate and mucin metabolism compared to the periodontitis group.

## Discussion

Metagenomics and metatranscriptomics are state-of-the-art approaches to infer microbiome composition and function; however, a paucity of robust, interpretable analytical frameworks remains a challenge^9, 11, 32^. Here, we describe the construction, validation, and application of ANDROMEDA, a non-redundant gene catalog of the oral microbiome with integrated taxonomic and functional annotations for interpretable function-centric analysis of oral metagenomic and metatranscriptomic data. ANDROMEDA was constructed by curating publicly available metagenomes, metagenome-assembled genomes (MAG), and reference genomes. The majority of data used to construct ANDROMEDA were MAGs sourced from the Human Reference Oral Microbiome (HROM) database^26^, generated from geographically and demographically diverse oral metagenomes. In addition to independently processing over a thousand metagenomes from the HMP and incorporating reference bacterial and fungal genomes from the expanded oral microbiome database^25^, we were deliberate in expanding ANDROMEDA by including additional reference genomes of eukaryotic viruses^33^ (*Alphapapillomavirus*, *Betacoronavirus*, *Alphainfluenzavirus*, *Mastadenovirus*, *Enterovirus*, *Simplexvirus*) and fungi^34^ (*Aspergillus, Candida, Fusarium, Penicillium, Rhodotorula*) that could be permanent or transient members of the oral microbiome. The resulting gene catalog comprises ∼7 million non-redundant genes with taxonomic and functional annotations and is accompanied by an analytical suite for the analysis of oral microbiome shotgun metagenomic and metatranscriptomic data (**Figure S3**). Though we do not test it here, the gene-centric construction could also enable ANDROMEDA to serve as a reference for metaproteomic data analysis.

ANDROMEDA is not the first reference catalog for the oral microbiome. The earliest efforts to catalog the human oral microbiome are described by Chen et al. who constructed the initial Human Oral Microbiome Database (HOMD)^35^, which has since been expanded (eHOMD)^25^. The eHOMD database curates annotated reference genomes that capture the members of the oral microbiome and was designed to be searched via BLAST and serve as a reference for 16S rRNA gene amplicon mapping for metataxonomic analysis. Concurrent with the construction of ANDROMEDA, Cha et al.^26^ released the Human Reference Oral Microbiome (HROM), an oral microbiome genome and gene catalog. To generate HROM, the authors followed a comparable metagenomic processing pipeline used for ANDROMEDA. HROM includes the eHOMD isolates and metagenome-assembled genomes from nearly 8,000 geographically and demographically diverse oral shotgun metagenomes. The HROM catalog is available as dereplicated genomes, a non-redundant gene set, and reference indexes for Kraken^28^ and MetaPhlAn^29^. ANDROMEDA expands on both of these earlier resources and is fundamentally unique because of its curated taxonomic and functional annotations and, more importantly, its analytical framework, which is provided as easy-to-implement software that delivers biologically interpretable output (**Figure S3**). Specifically, analyzing metagenomic and metatranscriptomic data with harmonized gene-level taxonomic and functional annotations in ANDROMEDA empowers the user to directly assess which microbial functions are present/expressed and which taxa contribute to their presence/expression. We demonstrate this utility by assessing microbial functions in metagenomic and metatranscriptomic data across oral sites and in different oral pathologies. Additionally, we demonstrate that ANDROMEDA outperforms other tools for inferring taxonomic relative abundance.

Consistent with previous studies, the ANDROMEDA-inferred taxonomic composition differed between oral sites, reflecting the distinct microbial communities each niche supports^5, 16, 17^. ANDROMEDA’s gene-centric framework enabled us to further resolve compositional heterogeneity between oral sites by assessing differentially prevalent KEGG and CAZy functions and identifying which taxa contributed these differentially prevalent functions. In our investigation of the differentially prevalent KEGG functions, we identified pathways related to nutrient and metabolite uptake and cellular stress responses in the gingival and tongue dorsum communities. The specific pathways reflected both the physiology of the bacteria harboring them and the unique environment at each sub-anatomic site. On the dorsum of the tongue, the enriched functions enable the reduction of readily available dietary nitrate to nitrite. Nitrites can be further converted to ammonium and nitric oxide, which are critical metabolites that have implications for human oral and systemic health^36^. The dorsum of the tongue was also enriched in pathways for the uptake and catabolism of salivary mucins, which are also abundant on the surface of the tongue^37^. In the gingiva, functions related to osmotic and oxidative stress response pathways were enriched, which is consistent with the local milieu in the gingival sulcus. In addition to hypotonic saliva, gingival crevicular fluid is made of isotonic plasma transudate rich in choline and betaine^38^, so it is likely necessary for the bacteria inhabiting the gingival sulcus to adapt to fluctuations in local osmolarity. The gingival sulcus is also characterized by neutrophil recruitment and activation, resulting in heightened local concentrations of reactive oxygen species that resident bacteria need to respond to^39–41^.

The differentially prevalent CAZy functions further supported the site-specific functional enrichment. On the dorsum of the tongue, the CAZy functions involved the metabolism of dietary carbohydrates such as chitin, amino-sugars, and other monosaccharides, likely reflecting the direct, prolonged contact between the tongue and dietary substrates during eating. The tongue is also enriched for CAZy functions involved in the cleavage and utilization of host glycans, including keratin and heparin sulfates. In the gingiva, the higher prevalence of CAZy functions indicates bacterial carbohydrate utilization primarily through alpha-amylases. The gingiva also had a higher prevalence of functions related to bacterial cell wall maintenance through mycoloylation, especially in *Corynebacterium* species. The resulting robust, mycolic acid-containing cell wall is well suited to the gingival space, where a thicker outer wall limits solute and nutrient exchange^42^, a feasible mode of living in the gingival cavity where the tooth can serve as a more permanent attachment point and serves as a scaffold from which *Corynebacterium* can grow as polar extending filaments^43^.

An important caveat to consider is that the differential prevalence analysis of KEGG and CAZy functions simply asks how a given function is distributed across different oral sites. It does not imply exclusivity, nor does it indicate that those functions are actively expressed and functioning as inferred in our interpretation. Instead, we present this analysis to demonstrate how the gene-level functional and taxonomical annotations that compose ANDROMEDA yield biologically tractable and interpretable inferences which can be further investigated by metatranscriptomics, metabolomics, and metaproteomics and validated with *in vivo* and *in vitro* models^44–46^.

We further demonstrate how ANDROMEDA can enable integration of paired metagenomic and metatranscriptomic sequence datasets using data from a previously published cross-sectional study comparing the salivary microbiome of participants with dental caries or periodontitis to healthy controls^30^. As in the original study, we found *Streptococcus* species contributed more to the metatranscriptome than the metagenome. We also calculated the ratio of metatranscriptomic to metagenomic reads for the differentially expressed functions and found it to be less than one for most functions and taxa. The original study interpreted this as reflecting differences in microbial activity; we propose an additional explanation, namely that differences in RNA versus DNA stability in dead bacteria or saliva^47^, where less stable RNA species would deflate the ratio, may also contribute.

Our re-analysis of the differential gene expression with ANDROMEDA builds on the original findings by improving functional resolution and contextualizing which microbes are expressing the differentially expressed functions. Additionally, since the metagenomics and metatranscriptomics are both processed with ANDROMEDA, we are able to directly correct metatranscriptomic read counts by the metagenomic abundance to assess gene regulation. As in the original analysis, our analysis with ANDROMEDA identified differences in carbohydrate utilization and uptake between healthy controls and dental caries, especially for maltose. Our results suggest that in healthy controls, the uptake of disaccharides such as maltose occurs predominantly through the phosphoenolpyruvate-dependent phosphotransferase system (PTS), which uses phosphoenolpyruvate (PEP) to concurrently phosphorylate and import maltose (or other mono-/disaccharides). In dental caries, the import and utilization of maltose are driven by ATP-dependent ABC transporters and are followed by phosphorylation and catabolism. With the taxonomic assignments afforded by ANDROMEDA, we found that this ATP-dependent transport in dental caries is likely driven by *Lactobacillus* species, which are known to contribute to the pathophysiology of dental caries by lowering pH through carbohydrate fermentation to lactic acid^48^. The shift in carbohydrate import from the PTS to a non-PTS mechanism could also reflect changes in microbial energetics and nutrient availability. The PTS mechanism diverts PEP from the cellular pool to import specific mono-/disaccharides with high specificity^49^ and is characteristic of a nutrient-scavenging phenotype when nutrient availability is limited^49^. By contrast, the ATP-dependent ABC transporters expressed in dental caries utilize the free pool of cellular ATP to transport mono-/disaccharides with less specificity than the PTS, reflecting a nutrient-rich microenvironment where ATP is readily available^50^. The increased expression of the non-PTS mechanism by *Lactobacillus* species in dental caries could indicate rapid carbohydrate uptake and fermentation that lowers pH and contributes to disease progression.

In assessing healthy controls and periodontitis samples, our analysis highlights an asaccharolytic shift in microbial metabolism from carbohydrate and glycan nutrient sources toward fatty acid and protein catabolism. We also observed higher expression of heme degradation and iron acquisition genes, which could be coupled with the concomitant increase in nitrite reduction^31^. Together, these periodontitis gene expression profiles may reflect changes in the periodontal crevicular microenvironment during disease. The crevicular exudate in periodontitis is characterized by a pro-inflammatory milieu enriched with proteins and immune cells^51^. Increased local peptide and protein levels could explain the shift in microbial metabolism from carbohydrate utilization to protein catabolism^52^. The immune cell infiltrate in periodontitis includes a mixture of innate and adaptive immune cells^53^, including neutrophils^54^, which can increase local reactive nitrogen species. The increase in reactive nitrogen species, together with the anaerobic microenvironment in the gingival sulcus, could explain the increased expression of nitrite reduction machinery.

The differential expression results generally agree between the original study and our analysis; however, our analysis with ANDROMEDA presents findings not detected in the original study. These discrepancies could result from the rarefaction implemented in the original study or, more likely, reflect differences in analytical approaches. The original paper mapped reads to an uncurated NCBI non-redundant protein database, which is susceptible to significant off-target mapping^55^, whereas ANDROMEDA is a curated reference for the oral microbiome. The most fundamental advance, however, is that ANDROMEDA’s curated taxonomic annotation allowed us to identify the specific taxa contributing to the expression of each differentially expressed function, an analysis that was not possible with the framework used in the original study and remains difficult to achieve transparently or interpretably with other tools^56^.

We constructed ANDROMEDA to enable function-centric analysis of the oral microbiome to advance our mechanistic understanding of its role in human health and disease. Through validation and implementation, we demonstrated that ANDROMEDA is a powerful tool for drawing biologically relevant, interpretable conclusions from oral metagenomics and metatranscriptomics, though limitations and room for improvement remain. First, future iterations could expand ANDROMEDA’s geographic representation by incorporating data from Africa, Central America, most of South America, the Middle East, South Asia, and Eastern Europe. Additionally, ANDROMEDA could be broadened to include data from individuals across a wider range of ages and oral pathologies. Despite these limitations, we expect ANDROMEDA will enable investigations of the oral microbiome that deliver mechanistic and functional understanding that is primed for experimental or clinical validation and will subsequently improve human health.

## Methods

### Metagenomics Processing and Curating Genomes

We incorporated 1,003 publicly available metagenomes generated for the Human Microbiome Project (HMP)^57^ from relevant body sites, including the gingiva, dorsum of the tongue, buccal mucosa, palatine tonsil, throat, saliva, and hard palate. The metagenomes underwent ribosomal RNA removal with SortMeRNA (v2.1b)^58^ followed by quality control using fastp^59^ with a sliding window approach (window size = 4, mean quality threshold = 20), poly-G tail trimming enabled, and a minimum read length of 50 bp. Reads failing the paired-end filter were retained as unpaired outputs. Metagenomes with fewer than 1×10E^7^ post-QC reads (n=297, ∼23%) were removed from the dataset. The filtered, post-QC, reads from the remaining 1,003 metagenomes (∼77%) were assembled with metaSPAdes (v4.2.0)^60^ and subsequently binned independently using MaxBin^61^ (v2.2.7, -min_contig_length 500), MetaBAT^62^ (v2.12.1, --maxEdges 500), and COMEBin^63^ (v1.0.4). MetaWRAP^64^ (v1.3.2) was used to refine and consolidate the resulting bins (bin_refinement -c 70 -x 10) and taxonomy was assigned using the GTDB-TK^65^ (v2.1.1, classify_wf command and reference database release 207). A total of 20,886 MAGs were generated from the 1,003 metagenomes and combined with 145,157 additional publicly available MAGs from the Human Reference Oral Microbiome database^26^ for a total of 166,043 MAGs with a CheckM completion >70% and contamination <10%. The remaining unbinned contigs were also included in ANDROMEDA. Taxonomy for the unbinned contigs was determined via blastn^66^ with the core_nt database (release 20241113). Additionally, the metagenomes were supplemented with RefSeq bacterial genomes from the expanded Human Oral Microbiome Database^25^ (n=2689) as well as RefSeq genomes from selected viruses, including the PaVE Human papillomavirus database^67^, (n=541) and fungal species (n=151) (**Table S1**). A total of 3,382 RefSeq genomes were included.

### Generating Non-Redundant Genes and Annotations

Bakta^68^ (v1.9.4) was used to annotate genes in the MAGs, unbinned contigs, and bacterial RefSeq genomes. All non-bacterial RefSeq genomes retained their RefSeq gene annotations. There was a total of 180,915,660 genes prior to clustering, and each gene retained the taxonomic annotation of its source (*i.e.*, isolate genome, MAG, unbinned contig). The non-redundant gene set was generated by clustering all genes using MMSeq2^69^ (v13-45111, cluster --min-seq-id 0.95 -c 0.9 --cluster-mode 2 --cov-mode 1 --spaced-kmer-mode 0 --kmer-per-seq 1000 --kmer-per-seq-scale 0 -s 4 --alignment-mode 3) into a total of 10,305,057 gene-clusters. Each gene-cluster was assigned a representative gene based on the longest gene length and average identity to the member genes of that cluster. The taxonomy for each resulting cluster was assigned by the taxonomy of the constituent genes, where clusters were assigned to the taxa best represented by their constituent genes (see **Figure 1E**). We further consolidated cluster representative genes by removing genes shorter than 200 nucleotides and consolidating genes with high-identity matches to another gene using an all-vs-all blastn search. Finally, genes were manually curated to remove contaminant taxa (*i.e.*, eukaryotic plant and animal taxa resembling dietary components), yielding 6,980,760 non-redundant genes. Functional annotations for the non-redundant genes were inferred by eggNOG-mapper (v3.0.0-beta6)^27^ using Diamond (v2.1.9) and eggNOG-DB (v7.0.0)^70^. The CAZy functional annotations were further refined using dbcan3 (v5.2.9)^71^.

### Inferring Community Composition with ANDROMEDA

We provide software to infer the composition of oral metagenomic and metatranscriptomic data by mapping reads to the ANDROMEDA non-redundant gene catalog (https://github.com/ravel-lab/ANDROMEDA). Reads are first aligned to the ANDROMEDA Bowtie2 index using Bowtie2^72^ (v2.2.3) in end-to-end mode with the --very-sensitive preset (-N 0 -L 20 -D 20 -R 3) and --seed 999 -k 10 --sam-no-qname-trunc --no-unal. By default, Bowtie2 reports a single, randomly selected alignment for reads with multiple equally good matches, which can distort reported read counts among closely related genes. We therefore retained up to ten alignments per read (-k 10) and processed the resulting SAM files with samtools^73^ (v1.11) and a custom Python 3 script. Reads with multiple equally scoring alignments were assigned to the gene with the highest overall coverage. Gene-level read counts were then gene-length corrected and aggregated by taxonomic assignment to estimate the relative abundance of each taxon.

### Mock Community Generation and Validation

We generated 20 mock communities to validate community composition inferred by ANDROMEDA. Each community was assembled from a set of human oral microbiome isolate genomes, including the eHOMD database^25^ and fungal and human viral RefSeq genomes. Each community contained 25 target genera: 21 oral-associated bacterial genera (*Actinomyces*, *Pauljensenia*, *Arachnia*, *Corynebacterium*, *Rothia*, *Streptococcus*, *Gemella*, *Granulicatella*, *Veillonella*, *Prevotella*, *Porphyromonas*, *Capnocytophaga*, *Fusobacterium*, *Leptotrichia*, *Neisseria*, *Lautropia*, *Haemophilus*, *Haemophilus D*, *Cardiobacterium*, *Campylobacter A*, and *Cutibacterium*), one fungal genus (*Candida*), and three viral groups (human papillomavirus, human herpesvirus, and human adenovirus).

The expected relative abundances for each simulated mock community were assigned hierarchically. First, genus-level abundances were drawn from a symmetric Dirichlet distribution (α = 0.75) over all 25 genera. This produces uneven, realistic abundance profiles in which a few genera dominate, and others are rare. Next, up to three genomes from different species per genus were randomly selected without replacement from the corresponding taxonomic assignment table. Each genus abundance was then partitioned among its selected genomes using a second symmetric Dirichlet draw (α = 0.5), giving strong unevenness at the species/strain level. Paired-end reads were simulated for each community with InSilicoSeq^74^ (v2.0.1, --model HiSeq -n_reads 10E6 --seed 99).

The composition of each mock community was inferred with ANDROMEDA (see methods above), Kraken2^28^ (v2.17.1), and MetaPhlAn4^29^ (v4.2.5). Kraken2 and MetaPhlan4 compositions were inferred with the respective pre-compiled human reference oral microbiome (HROM) database^26^ (https://www.decodebiome.org/HROM/listdir.php).

### Statistical Analyses

Differences in the relative abundance of each taxon across oral sites were assessed with the Kruskal-Wallis test. Differences in the prevalence of microbial functions between oral sites were assessed with the chi-squared test, with a function considered present in a sample if at least one read mapped to it. For all analyses, p-values were corrected for multiple testing with the Benjamini-Hochberg procedure to control the false discovery rate.

Differential expression of microbial KEGG functions in salivary metatranscriptomes was assessed with DESeq2^75^ (v1.44.0) with the metatranscriptome read counts normalized for abundance in the metagenome. Read counts per KEGG ortholog (KO) from the metatranscriptome and metagenome were matched by participant, and only participants with both data types were included. KOs with a mean of more than 10 metatranscriptome reads per sample that were also detected in the metagenome were retained. Library-size factors were estimated separately for the metatranscriptomes and the metagenomes using DESeq2’s “poscounts” method, which accommodates sparse count data. To correct for gene abundance, we computed a KO- and sample-specific normalization factor: metagenome counts plus a pseudocount of 1, divided by the metagenome size factor and multiplied by the metatranscriptome size factor. Each KO’s factors were then rescaled to a geometric mean of 1. These factors replaced DESeq2’s per-sample size factors and act as an offset in the negative binomial model. They represent the number of transcript reads expected from sequencing depth and gene copy number alone, so the estimated fold changes reflect changes in transcript abundance relative to gene abundance (per-copy expression) rather than shifts in community composition. Models were fit with participant group as the only covariate (∼ group), and patients with dental caries and patients with periodontitis were each compared with healthy controls using Wald tests. Functions with *|log_2_FC| ≥ 1* and a Benjamini-Hochberg-adjusted p-value ≤ 0.05 were considered differentially expressed. (R version 4.4.1)

## Data Availability

Software for implementing ANDROMEDA and the scripts for generating the figures in this manuscript are made available at https://github.com/ravel-lab/ANDROMEDA.

## Author Contributions

I. Chaudry, Conceptualization, Methodology, Software, Validation, Data curation, Formal analysis, Writing – original draft, Writing – review and editing | M. France, Methodology, Writing – review and editing | J. Ravel, Conceptualization, Funding acquisition, Supervision, Writing – review and editing. All authors contributed to and approved the final version of the paper.

## Acknowledgements

This project was supported by the University of Maryland PIVOT Strategic Investment Initiative.

I.C. was supported by the National Institute of Allergy and Infectious Diseases training grant T32AI162579.

## Declaration of generative AI and AI-assisted technologies in the manuscript preparation process

During the preparation of this work, the author(s) used Claude to clarify and refine portions of the text in this manuscript and package software for deployment. The author(s) reviewed and edited the output as needed and take full responsibility for the content of the published article and software.

## Supplementals

**Figure S1:**
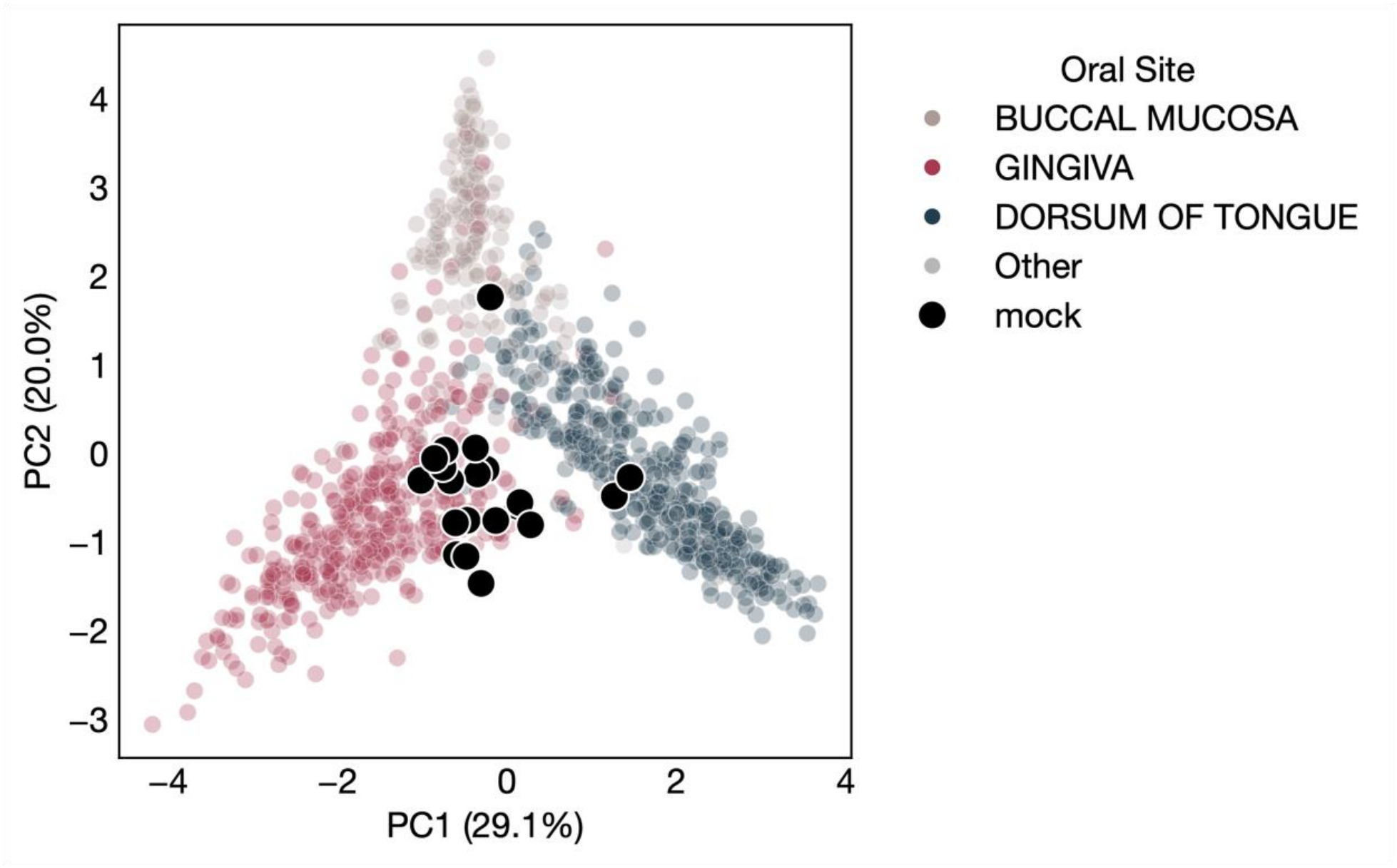
Mock Communities Resemble *In Vivo* Samples. A principal coordinate analysis of the top 10 most abundant genera in the *in vivo* metagenomes and the simulated mock communities that were used to benchmark ANDROMEDA. The *in vivo* samples are colored by the oral site they were collected from. The simulated mock communities are shown as large black points. The first principal component explained 29.1% of the variation observed and the second principal component explained 20.0% of the variation observed.

**Figure S2:**
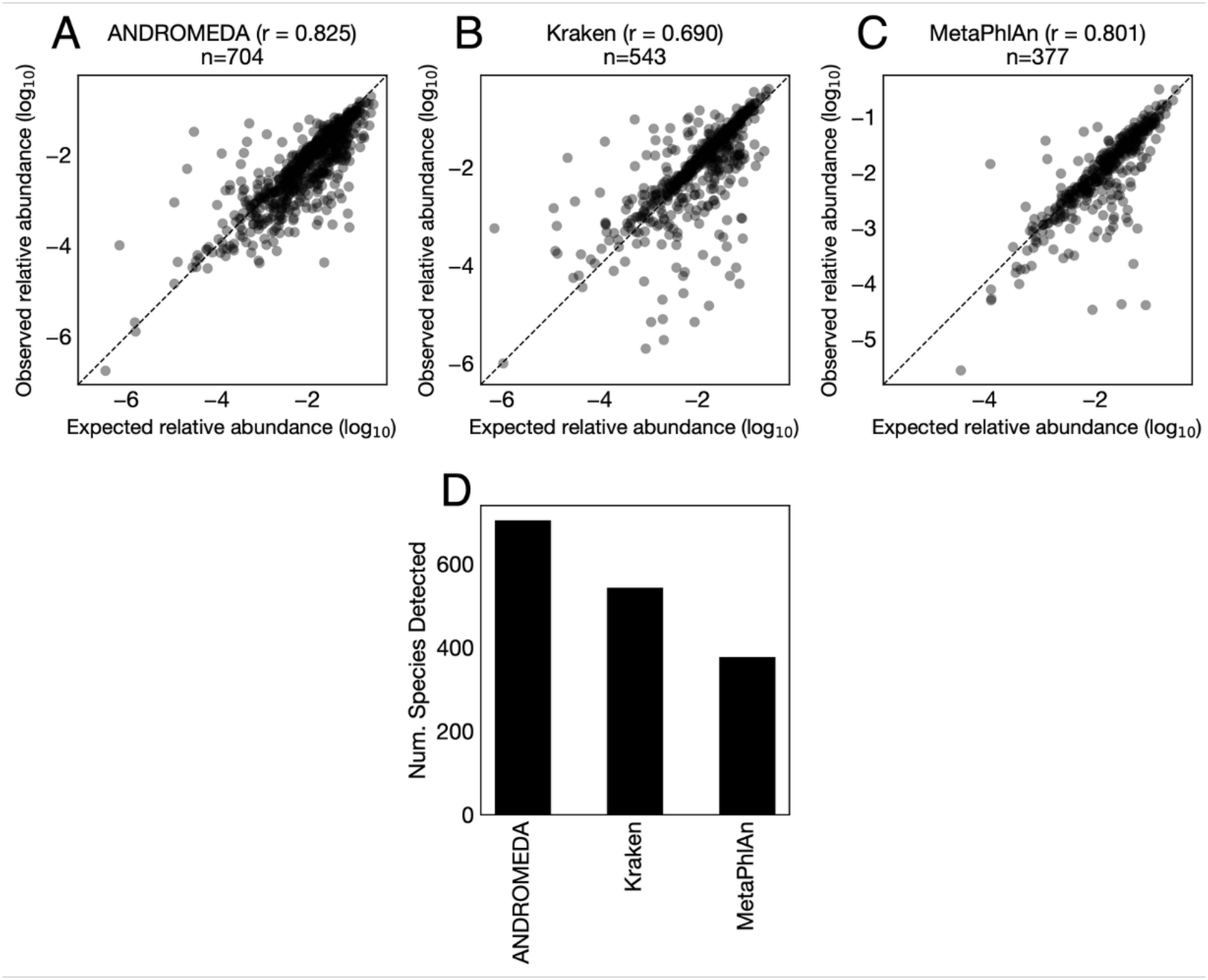
Validating Species-level Composition Inferred by ANDROMEDA for Simulated Mock Communities. (**A**) The correlation between the expected relative abundance of the simulated mock communities and observed relative abundance inferred by ANDROMEDA; Pearson r = 0.825 for the 704 detected species. (**B-C**) Correlation between expected and observed species-level relative abundance inferred by Kraken (Pearson r = 0.690 for the 543 detected species) and MetaPhlAn (r = 0.801 for the 377 detected species). (**D**) A barplot showing the number of species detected by each tool.

**Figure S3:**
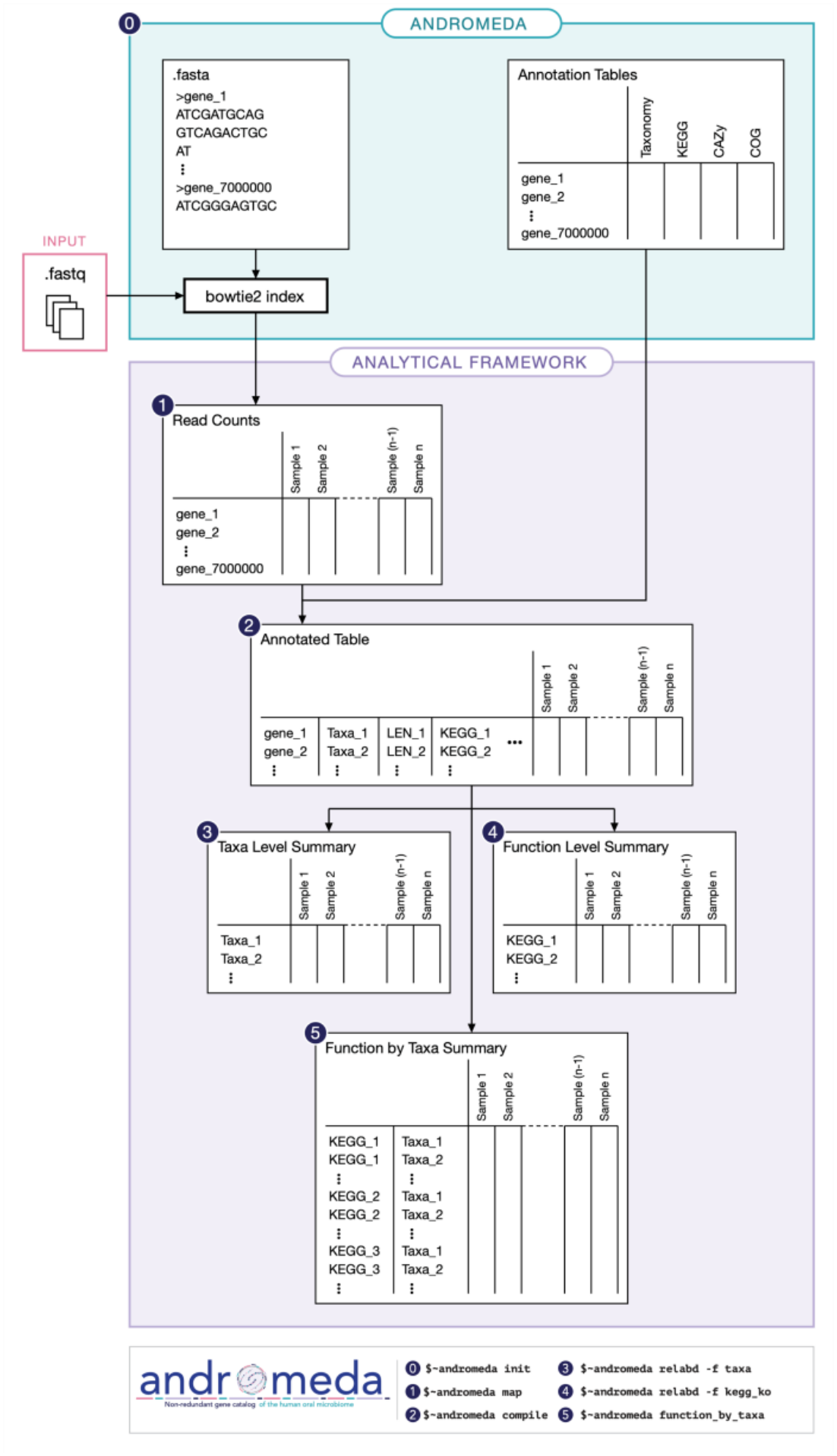
The ANDROMEDA Analytical Framework. A flow diagram summarizing the analytical framework afforded by ANDROMEDA. First, sequence read (fastq) files are mapped to the ANDROMEDA bowtie2 index (#1), and the output files are compiled with the co-packaged gene annotation files (#2). The resulting matrix can be processed to interrogate taxonomy (#3), functions (#4), and which taxa contribute to each function (#5). The specific commands in the software for each analysis are listed at the bottom. More details are available on the GitHub repository: https://github.com/ravel-lab/ANDROMEDA.

## References

1. Human Microbiome Project C. Structure, function and diversity of the healthy human microbiome. Nature. 2012;486(7402):207–14. Epub 2012/06/16. doi: 10.1038/nature11234. PubMed PMID: 22699609; PMCID: PMC3564958.

2. Proctor LM, Creasy HH, Fettweis JM, Lloyd-Price J, Mahurkar A, Zhou W, Buck GA, Snyder MP, Strauss JF, Weinstock GM, White O, Huttenhower C, The Integrative HMPRNC. The Integrative Human Microbiome Project. Nature. 2019;569(7758):641–8. doi: 10.1038/s41586-019-1238-8.

3. France M, Alizadeh M, Brown S, Ma B, Ravel J. Towards a deeper understanding of the vaginal microbiota. Nat Microbiol. 2022;7(3):367–78. doi: 10.1038/s41564-022-01083-2.

4. Byrd AL, Belkaid Y, Segre JA. The human skin microbiome. Nat Rev Microbiol. 2018;16(3):143–55. doi: 10.1038/nrmicro.2017.157.

5. Baker JL, Welch JLM, Kauffman KM, McLean JS, He X. The oral microbiome: diversity, biogeography and human health. Nat Rev Microbiol. 2024;22(2):89–104. doi: 10.1038/s41579-023-00963-6.

6. Coyte KZ, Schluter J, Foster KR. The ecology of the microbiome: Networks, competition, and stability. Science. 2015;350(6261):663–6. doi: 10.1126/science.aad2602.

7. Wilde J, Slack E, Foster KR. Host control of the microbiome: Mechanisms, evolution, and disease. Science. 2024;385(6706):eadi3338. doi: 10.1126/science.adi3338.

8. Qin Y, Wade PA. Crosstalk between the microbiome and epigenome: messages from bugs. J Biochem. 2018;163(2):105–12. doi: 10.1093/jb/mvx080. PubMed PMID: 29161429; PMCID: PMC5892391.

9. Ojala T, Kankuri E, Kankainen M. Understanding human health through metatranscriptomics. Trends Mol Med. 2023;29(5):376–89. doi: 10.1016/j.molmed.2023.02.002.

10. Zhang X, Li L, Butcher J, Stintzi A, Figeys D. Advancing functional and translational microbiome research using meta-omics approaches. Microbiome. 2019;7(1):154. Epub 20191206. doi: 10.1186/s40168-019-0767-6. PubMed PMID: 31810497; PMCID: PMC6898977.

11. Ojala T, Häkkinen A-E, Kankuri E, Kankainen M. Current concepts, advances, and challenges in deciphering the human microbiota with metatranscriptomics. Trends Genet. 2023;39(9):686–702. doi: 10.1016/j.tig.2023.05.004.

12. France MT, Chaudry I, Rutt L, Quain M, Shirtliff B, McComb E, Maros A, Alizadeh M, Hussain FA, Elovitz MA, Relman DA, Rahman A, Brotman RM, Price JT, Kassaro MP, Holm JB, Ma B, Ravel J. VIRGO2: an enhanced gene catalog of the vaginal microbiome provides insights into its functional and ecology complexity. Nat Commun. 2025. doi: 10.1038/s41467-025-67136-2.

13. Lobanov V, Gobet A, Joyce A. Ecosystem-specific microbiota and microbiome databases in the era of big data. Environ Microbiome. 2022;17(1):37. Epub 20220716. doi: 10.1186/s40793-022-00433-1. PubMed PMID: 35842686; PMCID: PMC9287977.

14. Deo PN, Deshmukh R. Oral microbiome: Unveiling the fundamentals. J Oral Maxillofac Pathol : JOMFP. 2019;23(1):122–8. doi: 10.4103/jomfp.jomfp_304_18.

15. Mark Welch JL, Ramírez-Puebla ST, Borisy GG. Oral Microbiome Geography: Micron-Scale Habitat and Niche. Cell Host Microbe. 2020;28(2):160–8. doi: 10.1016/j.chom.2020.07.009.

16. Mark Welch JL. Social lives of bacteria as revealed through CLASI-FISH. Essays Biochem. 2026;70(3):335–46. doi: 10.1042/ebc20250042. PubMed PMID: 42614111; PMCID: PMC13538133.

17. Welch JLM, Dewhirst FE, Borisy GG. Biogeography of the Oral Microbiome: The Site-Specialist Hypothesis. Annual Review of Microbiology. 2019;73(1):1–24. doi: 10.1146/annurev-micro-090817-062503.

18. Lamont RJ, Koo H, Hajishengallis G. The oral microbiota: dynamic communities and host interactions. Nat Rev Microbiol. 2018;16(12):745–59. doi: 10.1038/s41579-018-0089-x. PubMed PMID: 30301974; PMCID: PMC6278837.

19. Struzycka I. The oral microbiome in dental caries. Pol J Microbiol. 2014;63(2):127–35. PubMed PMID: 25115106.

20. Miralda I, Uriarte SM. Periodontal Pathogens’ strategies disarm neutrophils to promote dysregulated inflammation. Mol Oral Microbiol. 2021;36(2):103–20. Epub 20201231. doi: 10.1111/omi.12321. PubMed PMID: 33128827; PMCID: PMC8048607.

21. Mivehchi H, Eskandari-Yaghbastlo A, Pour Bahrami P, Elhami A, Faghihinia F, Nejati ST, Kazemi KS, Nabi Afjadi M. Exploring the role of oral bacteria in oral cancer: a narrative review. Discov Oncol. 2025;16(1):242. doi: 10.1007/s12672-025-01998-2.

22. Sathish N, Wang X, Yuan Y. Human Papillomavirus (HPV)-associated Oral Cancers and Treatment Strategies. J Dent Res. 2014;93(7_suppl):29S–36S. doi: 10.1177/0022034514527969.

23. Marcillo DIE, Privitera GF, Rollo F, Latini A, Giuliani E, Benevolo M, Giuliani M, Pichi B, Pellini R, Donà MG. Microbiome analysis in individuals with human papillomavirus oral infection. Sci Rep. 2025;15(1):2953. doi: 10.1038/s41598-024-81607-4.

24. Zhang Y, D’Souza G, Fakhry C, Bigelow EO, Usyk M, Burk RD, Zhao N. Oral Human Papillomavirus Associated With Differences in Oral Microbiota Beta Diversity and Microbiota Abundance. J Infect Dis. 2022;226(6):jiac010. doi: 10.1093/infdis/jiac010.

25. Escapa IF, Chen T, Huang Y, Gajare P, Dewhirst FE, Lemon KP. New Insights into Human Nostril Microbiome from the Expanded Human Oral Microbiome Database (eHOMD): a Resource for the Microbiome of the Human Aerodigestive Tract. mSystems. 2018;3(6):e00187–18. doi: 10.1128/msystems.00187-18.

26. Cha JH, Kim N, Ma J, Lee S, Koh G, Yang S, Beck S, Byeon I, Lee B, Lee I. A high-quality genomic catalog of the human oral microbiome broadens its phylogeny and clinical insights. Cell Host Microbe. 2025. doi: 10.1016/j.chom.2025.10.001.

27. Cantalapiedra CP, Hernández-Plaza A, Letunic I, Bork P, Huerta-Cepas J. eggNOG-mapper v2: Functional Annotation, Orthology Assignments, and Domain Prediction at the Metagenomic Scale. Mol Biol Evol. 2021;38(12):5825–9. doi: 10.1093/molbev/msab293.

28. Wood DE, Lu J, Langmead B. Improved metagenomic analysis with Kraken 2. Genome Biol. 2019;20(1):257. doi: 10.1186/s13059-019-1891-0.

29. Blanco-Míguez A, Beghini F, Cumbo F, McIver LJ, Thompson KN, Zolfo M, Manghi P, Dubois L, Huang KD, Thomas AM, Nickols WA, Piccinno G, Piperni E, Punčochář M, Valles-Colomer M, Tett A, Giordano F, Davies R, Wolf J, Berry SE, Spector TD, Franzosa EA, Pasolli E, Asnicar F, Huttenhower C, Segata N. Extending and improving metagenomic taxonomic profiling with uncharacterized species using MetaPhlAn 4. Nat Biotechnol. 2023;41(11):1633–44. doi: 10.1038/s41587-023-01688-w.

30. Belstrøm D, Constancias F, Liu Y, Yang L, Drautz-Moses DI, Schuster SC, Kohli GS, Jakobsen TH, Holmstrup P, Givskov M. Metagenomic and metatranscriptomic analysis of saliva reveals disease-associated microbiota in patients with periodontitis and dental caries. npj Biofilms Microbiomes. 2017;3(1):23. doi: 10.1038/s41522-017-0031-4.

31. Tracy M, Sosa Alfaro V, Campeciño J, Hird K, Hegg EL, Lehnert N, Elliott SJ. Electrocatalytic Nitrite Reduction by a Monomeric NrfA: Commonality in Ammonification Mechanisms. Biochemistry. 2025;64(6):1359–69. Epub 20250303. doi: 10.1021/acs.biochem.4c00761. PubMed PMID: 40026019; PMCID: PMC11925055.

32. Bashiardes S, Zilberman-Schapira G, Elinav E. Use of Metatranscriptomics in Microbiome Research. Bioinform Biol Insights. 2016;10:BBI.S34610. doi: 10.4137/bbi.s34610.

33. Hernandez-Kapila YL, Kim RY, Gokhale SS, Lin YL, Dommisch H, Slots J, Weisenberger DJ. Oral virome in health and disease. J Am Dent Assoc. 2026;157(10):1092–104. Epub 20260421. doi: 10.1016/j.adaj.2026.01.019. PubMed PMID: 42012437; PMCID: PMC13101916.

34. Defta CL, Albu CC, Albu Ş D, Bogdan-Andreescu CF. Oral Mycobiota: A Narrative Review. Dent J (Basel). 2024;12(4). Epub 20240419. doi: 10.3390/dj12040115. PubMed PMID: 38668027; PMCID: PMC11049401.

35. Chen T, Yu WH, Izard J, Baranova OV, Lakshmanan A, Dewhirst FE. The Human Oral Microbiome Database: a web accessible resource for investigating oral microbe taxonomic and genomic information. Database (Oxford). 2010;2010:baq013. Epub 20100706. doi: 10.1093/database/baq013. PubMed PMID: 20624719; PMCID: PMC2911848.

36. Rosier BT, Takahashi N, Zaura E, Krom BP, MartÍnez-Espinosa RM, van Breda SGJ, Marsh PD, Mira A. The Importance of Nitrate Reduction for Oral Health. J Dent Res. 2022;101(8):887–97. Epub 20220223. doi: 10.1177/00220345221080982. PubMed PMID: 35196931.

37. Tabak LA. Structure And Function of Human Salivary Mucins. Critical Reviews in Oral Biology & Medicine. 1990;1(4):229–34. doi: 10.1177/10454411900010040201. PubMed PMID: 2129627.

38. Trujillo-Gonzalez I, Horita DA, Stegall J, Coble R, Paules EM, Lulla AA, Baah E, Bottiglieri T, Sha W, Kohlmeier M, Friday WB, Zeisel SH. Choline and betaine concentrations in plasma discriminate levels of dietary choline intake in healthy adults: analysis of a double-blind randomized crossover controlled feeding study. Am J Clin Nutr. 2026;123(4). doi: 10.1016/j.ajcnut.2026.101236.

39. Tonetti MS, Imboden MA, Lang NP. Neutrophil migration into the gingival sulcus is associated with transepithelial gradients of interleukin-8 and ICAM-1. J Periodontol. 1998;69(10):1139–47. doi: 10.1902/jop.1998.69.10.1139. PubMed PMID: 9802714.

40. Vitkov L, Muñoz LE, Schoen J, Knopf J, Schauer C, Minnich B, Herrmann M, Hannig M. Neutrophils Orchestrate the Periodontal Pocket. Front Immunol. 2021;Volume 12 - 2021. doi: 10.3389/fimmu.2021.788766.

41. Olsen I, Hajishengallis G. Major neutrophil functions subverted by Porphyromonas gingivalis. J Oral Microbiol. 2016;8(1):30936. doi: 10.3402/jom.v8.30936.

42. Modak M, Waturuocha UW, Saini DK, Bhatt A, Besra GS. Relating corynebacterial cell envelope layers to its biochemical and physical properties. Cell Surf. 2025;14:100162. Epub 20251116. doi: 10.1016/j.tcsw.2025.100162. PubMed PMID: 41333315; PMCID: PMC12666838.

43. Chimileski S, Borisy GG, Dewhirst FE, Mark Welch JL. Tip extension and simultaneous multiple fission in a filamentous bacterium. Proc Natl Acad Sci. 2024;121(37):e2408654121. doi: 10.1073/pnas.2408654121.

44. Dongari-Bagtzoglou A, Kashleva H. Development of a highly reproducible three-dimensional organotypic model of the oral mucosa. Nat Protoc. 2006;1(4):2012–8. doi: 10.1038/nprot.2006.323. PubMed PMID: 17487190; PMCID: PMC2699620.

45. Luo TL, Vanek ME, Gonzalez-Cabezas C, Marrs CF, Foxman B, Rickard AH. In vitro model systems for exploring oral biofilms: From single-species populations to complex multi-species communities. J Appl Microbiol. 2022;132(2):855–71. Epub 20210902. doi: 10.1111/jam.15200. PubMed PMID: 34216534; PMCID: PMC10505481.

46. Gopinath D, Pandiar D, Li Z, Panda S. Rodent models for oral microbiome research: considerations and challenges-a mini review. Front Oral Health. 2024;5:1439091. Epub 20241001. doi: 10.3389/froh.2024.1439091. PubMed PMID: 39421460; PMCID: PMC11484444.

47. Park NJ, Li Y, Yu T, Brinkman BM, Wong DT. Characterization of RNA in saliva. Clin Chem. 2006;52(6):988–94. Epub 20060406. doi: 10.1373/clinchem.2005.063206. PubMed PMID: 16601067; PMCID: PMC7108156.

48. Caufield PW, Schön CN, Saraithong P, Li Y, Argimón S. Oral Lactobacilli and Dental Caries: A Model for Niche Adaptation in Humans. J Dent Res. 2015;94(9 Suppl):110s–8s. Epub 20150310. doi: 10.1177/0022034515576052. PubMed PMID: 25758458; PMCID: PMC4547204.

49. Deutscher J, Aké FM, Derkaoui M, Zébré AC, Cao TN, Bouraoui H, Kentache T, Mokhtari A, Milohanic E, Joyet P. The bacterial phosphoenolpyruvate:carbohydrate phosphotransferase system: regulation by protein phosphorylation and phosphorylation-dependent protein-protein interactions. Microbiol Mol Biol Rev. 2014;78(2):231–56. doi: 10.1128/mmbr.00001-14. PubMed PMID: 24847021; PMCID: PMC4054256.

50. Schneider E. ABC transporters catalyzing carbohydrate uptake. Res Microbiol. 2001;152(3-4):303–10. doi: 10.1016/s0923-2508(01)01201-3. PubMed PMID: 11421277.

51. Fatima T, Khurshid Z, Rehman A, Imran E, Srivastava KC, Shrivastava D. Gingival Crevicular Fluid (GCF): A Diagnostic Tool for the Detection of Periodontal Health and Diseases. Molecules. 2021;26(5). Epub 20210224. doi: 10.3390/molecules26051208. PubMed PMID: 33668185; PMCID: PMC7956529.

52. Basic A, Dahlén G. Microbial metabolites in the pathogenesis of periodontal diseases: a narrative review. Front Oral Health. 2023;4:1210200. Epub 20230614. doi: 10.3389/froh.2023.1210200. PubMed PMID: 37388417; PMCID: PMC10300593.

53. Hascoët E, Blanchard F, Boutet MA, Dutilleul M, Guicheux J, Lesclous P, Cloitre A. Characterization of immune cells in periodontitis using a new histological immunologic gingival (IG) score. Sci Rep. 2026;16(1):2236. Epub 20260116. doi: 10.1038/s41598-025-25014-3. PubMed PMID: 41545496; PMCID: PMC12816066.

54. Sansores-España LD, Melgar-Rodríguez S, Vernal R, Carrillo-Ávila BA, Martínez-Aguilar VM, Díaz-Zúñiga J. Neutrophil N1 and N2 Subsets and Their Possible Association with Periodontitis: A Scoping Review. Int J Mol Sci. 2022;23(20). Epub 20221011. doi: 10.3390/ijms232012068. PubMed PMID: 36292925; PMCID: PMC9603394.

55. Chorlton SD. Ten common issues with reference sequence databases and how to mitigate them. Frontiers in Bioinformatics. 2024;Volume 4 - 2024. doi: 10.3389/fbinf.2024.1278228.

56. Beghini F, McIver LJ, Blanco-Míguez A, Dubois L, Asnicar F, Maharjan S, Mailyan A, Manghi P, Scholz M, Thomas AM, Valles-Colomer M, Weingart G, Zhang Y, Zolfo M, Huttenhower C, Franzosa EA, Segata N. Integrating taxonomic, functional, and strain-level profiling of diverse microbial communities with bioBakery 3. eLife. 2021;10:e65088. doi: 10.7554/elife.65088.

57. Turnbaugh PJ, Ley RE, Hamady M, Fraser-Liggett CM, Knight R, Gordon JI. The Human Microbiome Project. Nature. 2007;449(7164):804–10. doi: 10.1038/nature06244.

58. Kopylova E, Noé L, Touzet H. SortMeRNA: fast and accurate filtering of ribosomal RNAs in metatranscriptomic data. Bioinformatics. 2012;28(24):3211–7. doi: 10.1093/bioinformatics/bts611.

59. Chen S, Zhou Y, Chen Y, Gu J. fastp: an ultra-fast all-in-one FASTQ preprocessor. Bioinformatics. 2018;34(17):i884–i90. doi: 10.1093/bioinformatics/bty560.

60. Nurk S, Meleshko D, Korobeynikov A, Pevzner PA. metaSPAdes: a new versatile metagenomic assembler. Genome Res. 2017;27(5):824–34. doi: 10.1101/gr.213959.116.

61. Wu Y-W, Simmons BA, Singer SW. MaxBin 2.0: an automated binning algorithm to recover genomes from multiple metagenomic datasets. Bioinformatics. 2016;32(4):605–7. doi: 10.1093/bioinformatics/btv638.

62. Kang DD, Li F, Kirton E, Thomas A, Egan R, An H, Wang Z. MetaBAT 2: an adaptive binning algorithm for robust and efficient genome reconstruction from metagenome assemblies. PeerJ. 2019;7. doi: 10.7717/peerj.7359.

63. Wang Z, You R, Han H, Liu W, Sun F, Zhu S. Effective binning of metagenomic contigs using contrastive multi-view representation learning. Nat Commun. 2024;15(1):585. doi: 10.1038/s41467-023-44290-z.

64. Uritskiy GV, DiRuggiero J, Taylor J. MetaWRAP—a flexible pipeline for genome-resolved metagenomic data analysis. Microbiome. 2018;6(1). doi: 10.1186/s40168-018-0541-1.

65. Chaumeil P-A, Mussig AJ, Hugenholtz P, Parks DH. GTDB-Tk: a toolkit to classify genomes with the Genome Taxonomy Database. Bioinformatics. 2019;36(6):1925–7. doi: 10.1093/bioinformatics/btz848.

66. Camacho C, Coulouris G, Avagyan V, Ma N, Papadopoulos J, Bealer K, Madden TL. BLAST+: architecture and applications. BMC Bioinform. 2009;10:421. Epub 20091215. doi: 10.1186/1471-2105-10-421. PubMed PMID: 20003500; PMCID: PMC2803857.

67. Van Doorslaer K, Li Z, Xirasagar S, Maes P, Kaminsky D, Liou D, Sun Q, Kaur R, Huyen Y, McBride AA. The Papillomavirus Episteme: a major update to the papillomavirus sequence database. Nucleic Acids Res. 2017;45(D1):D499–D506. Epub 20161005. doi: 10.1093/nar/gkw879. PubMed PMID: 28053164; PMCID: PMC5210616.

68. Schwengers O, Jelonek L, Dieckmann MA, Beyvers S, Blom J, Goesmann A. Bakta: rapid and standardized annotation of bacterial genomes via alignment-free sequence identification. Microb Genom. 2021;7(11). doi: 10.1099/mgen.0.000685. PubMed PMID: 34739369; PMCID: PMC8743544.

69. Steinegger M, Söding J. MMseqs2 enables sensitive protein sequence searching for the analysis of massive data sets. Nat Biotechnol. 2017;35(11):1026–8. doi: 10.1038/nbt.3988.

70. Hernández-Plaza A, Deng Z, Robledo-Yagüe F, Szklarczyk D, von Mering C, Bork P, Huerta-Cepas J. eggNOG v7: phylogeny-based orthology predictions and functional annotations. Nucleic Acids Res. 2026;54(D1):D402–D8. doi: 10.1093/nar/gkaf1249.

71. Zheng J, Ge Q, Yan Y, Zhang X, Huang L, Yin Y. dbCAN3: automated carbohydrate-active enzyme and substrate annotation. Nucleic Acids Res. 2023;51(W1):W115–W21. doi: 10.1093/nar/gkad328.

72. Langmead B, Salzberg SL. Fast gapped-read alignment with Bowtie 2. Nat Methods. 2012;9(4):357–9. Epub 20120304. doi: 10.1038/nmeth.1923. PubMed PMID: 22388286; PMCID: PMC3322381.

73. Li H, Handsaker B, Wysoker A, Fennell T, Ruan J, Homer N, Marth G, Abecasis G, Durbin R, Genome Project Data Processing S. The Sequence Alignment/Map format and SAMtools. Bioinformatics. 2009;25(16):2078–9. Epub 20090608. doi: 10.1093/bioinformatics/btp352. PubMed PMID: 19505943; PMCID: PMC2723002.

74. Gourle H, Karlsson-Lindsjo O, Hayer J, Bongcam-Rudloff E. Simulating Illumina metagenomic data with InSilicoSeq. Bioinformatics. 2019;35(3):521–2. doi: 10.1093/bioinformatics/bty630. PubMed PMID: 30016412; PMCID: PMC6361232.

75. Love MI, Huber W, Anders S. Moderated estimation of fold change and dispersion for RNA-seq data with DESeq2. Genome Biol. 2014;15(12). doi: 10.1186/s13059-014-0550-8.

